# Surprising efficiency of fusogen-mediated endosomal escape

**DOI:** 10.64898/2026.12.18.772345

**Authors:** Joshua M. Devier, Jamie L.Y. Wu, Jenny Moore, Wayne Ngo, Hannia V. Balcorta, Roberto Adrian Contreras-Moheno, Wilson Poon, Jennifer A. Doudna

**Author notes:** Corresponding author: Jennifer A. Doudna **Email:**. J.M.D. and J.L.Y.W. contributed equally to this work. **Author Contributions:** J.M.D., J.L.Y.W., and J.A.D. designed research; J.M.D., J.L.Y.W., J.M., H.V.B., R.A.C., W.P., and J.A.D. performed research; W.N., H.V.B., R.A.C., W.P., and J.A.D. contributed new reagents/analytic tools; J.M.D., J.L.Y.W., J.M., W.N., H.V.B., R.A.C., W.P., and J.A.D. analyzed data; and J.M.D., J.L.Y.W., W.N., J.M., and J.A.D. wrote the paper.

## Abstract

Delivery of molecules into targeted cells is fundamental to both natural biological processes and engineered strategies for research and clinical applications. Viruses have evolved fusogen proteins to employ receptor-mediated endocytosis for trafficking to the cytosol and nucleus, but comparative cellular trafficking efficiency of nonviral particles has been unknown. Here, we quantified endosomal escape efficiencies of four distinct particles including fusogen-bearing enveloped delivery vehicles (EDVs), lentivirus, lipid nanoparticles (LNPs), and liposomes. In contrast to LNPs and liposomes that showed endosomal escape efficiencies at and around 5.9%, EDV-delivered molecules escaped endosomes with ∼100% efficiency that was higher than the escape efficiencies of lentiviral vector controls. EDV endosomal escape efficiency corresponded to the density, receptor binding capability and pH sensing properties of fusogen molecules expressed in EDV-producing cells. These results suggest that tuning fusogen density is critical to particle-mediated molecular cargo delivery, a finding that could enable design of more effective cytoplasmic delivery.

**Significance Statement:** Macromolecular delivery is a significant barrier to the widespread application of genomic medicine. The ability of biologically inspired particles to enter and escape endosomes following endocytosis is central to their utility for molecular delivery, yet the efficiency of this capability is largely unknown. Here, we show that virally derived enveloped delivery vehicles (EDVs) escape the endosome at a surprising near-perfect efficiency, compared to single-digit rates measured for liposomes and lipid nanoparticles (LNPs). We find that per-particle fusogen density tunes endosomal escape efficiency and that fusogen-optimized particles may be co-presented with single-chain antibody fragments (scFvs) for efficient targeted delivery. Our findings highlight EDVs’ potential for efficient intracellular delivery via density-optimized fusogens.

## Introduction

Nanoparticles (1–200 nm in diameter) can encapsulate and traffic therapeutic molecules including genome editors into cells in the body. Cells take up nanoparticles using various endocytic pathways that result in particle entrapment in endosomes, the organelles responsible for molecular sorting. Particles (including viruses) and their contents are often trafficked from endosomes to lysosomes, where they are degraded. Consequently, endosomal entrapment is a major barrier to therapeutic macromolecule delivery because molecular cargo can be degraded or diverted before providing therapeutic effects (1–3).

Enveloped delivery vehicles (EDVs) show promise as a macromolecular delivery platform by using viral fusogens for cellular binding and entry. However, the endosomal trafficking behavior of such virally derived particles has not yet been investigated and may hold clues to both the function of fusogens and improved EDV engineering. Derived from lentivirus, EDVs package Cas9 ribonucleoproteins (RNPs) for delivery and genome editing in target cells. EDVs have recently been used to engineer the genomes of T cells *in vivo* and *in vitro* (4–6). Unlike lipid nanoparticles (LNPs) and synthetic lipid vesicles (i.e., liposomes) that escape endosomes inefficiently (∼6%) (2, 3), EDVs are engineered with surface-displayed fusogen proteins capable of fusing adjacent lipid bilayers. This fusion of opposing lipid membranes is thought to promote endosomal escape (7, 8).

We wondered how the endosomal escape efficiencies of EDVs compare to those of LNPs, liposomes, and intact lentivirus. Previous studies were often performed with disparate assays (e.g., TEM, barcode sequencing, RBC hemolysis) that make direct comparisons challenging (2, 3, 9). Here, we quantified the endosomal escape efficiency of four distinct types of nanoparticles (LNPs, liposomes, lentivirus, and EDVs) using a split-luciferase assay adapted specifically for nanoparticles (1). We found that the vesicular stomatitis virus G protein on the surface of EDVs mediated nearly 100% endosomal escape, compared to ∼6% or lower for fusogen-lacking LNPs and liposomes. Furthermore, we found that the surface density of the fusogen correlated with endosomal escape efficiency. Redirecting EDVs to other receptors resulted in changes in endosomal escape. Our split-luciferase assay establishes a common benchmark for delivery materials, showing that fusogens may provide a solution to the long-standing endosomal escape problem of synthetic delivery systems.

## Results

### EDVs escape the endosome with near-perfect efficiency

To quantify endosomal escape, we adapted a split-nanoluciferase assay that was used previously to quantify the trafficking behavior of cell-penetrating peptides (1). This assay employs a nanoluciferase enzyme that is split into a short 11-amino-acid peptide (HiBiT) and a larger 18 kDa protein (LgBiT) (10). To create a reporter cell line, we engineered expression of the LgBiT protein fused to β-actin in HEK293T cells using lentiviral integration (Fig. 1*A*). The actin fusion anchors LgBiT in the cell cytoplasm to limit its extracellular release (*SI Appendix*, Fig. S1*A*). We confirmed that LgBiT was expressed in the transduced cells by staining with an anti-LgBiT antibody, revealing a signal only in transduced cells (*SI Appendix*, Fig. S1*A*). The HiBiT peptide was tagged or packaged in various nanoparticle delivery constructs. After uptake and endosomal escape, LgBiT and HiBiT are expected to assemble in the cytoplasm (K_d_ = 0.7 nM), reconstituting a functional enzyme that catalyzes furimazine substrate cleavage in a light-releasing reaction (10). The intensity of the resulting luminescence is proportional to the amount of HiBiT in the cytoplasm, allowing quantification of endosomal escape (1).

**Figure 1.**
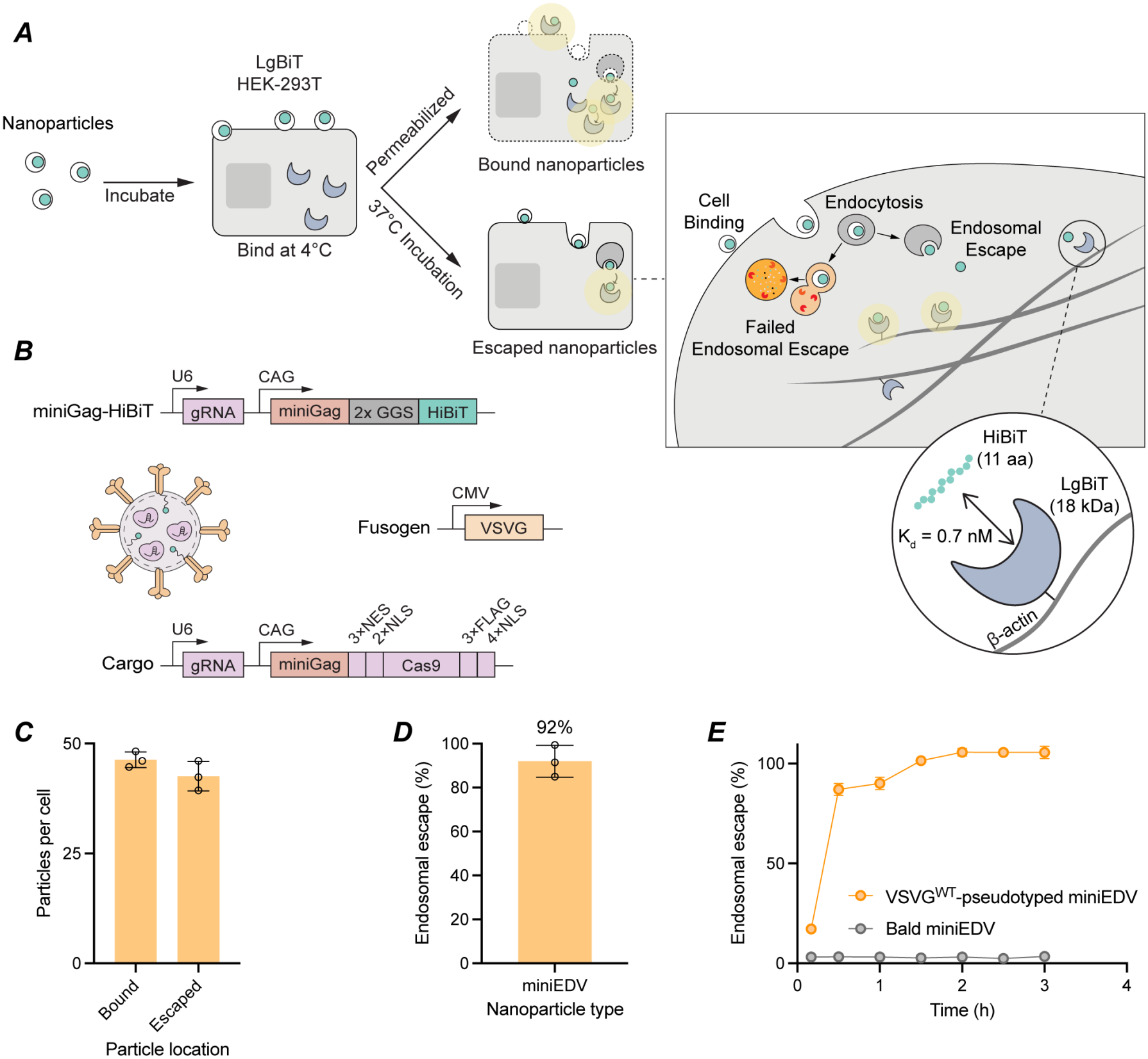
An adapted split-nanoluciferase assay quantified EDV endosomal escape. **(A)** Following cell binding, nanoparticles tagged with the HiBiT peptide can be endocytosed. These particles can subsequently traffic to lysosomes for degradation, be diverted to other locations, or undergo endosomal escape. Here, endosomal escape exposed the HiBiT peptide to the cytoplasm, where it can complex with cytosol-restricted LgBiT, forming nanoluciferase and generating luminescence. **(B)** Diagram of the miniEDV production plasmids and the particle tag plasmid consisting of the HiBiT peptide fused to the C-terminus of the miniGag protein. **(C)** 46.3 ± 1.8 EDV particles bound per cell, with 42.6 ± 3.3 escaping. **(D)** EDVs had a 91.94% ± 8.05% endosomal escape efficiency. **(E)** In an Endurazine-adapted assay, EDVs approached peak endosomal escape efficiency on the minutes timescale. The bald condition is below the limit of detection (LOD). Values are shown as mean ± standard deviation (SD) (n = 3). All error bars represent SD. All values were above the LOD and limit of quantification (LOQ) unless otherwise stated.

We used this assay to test the delivery efficiency of EDVs, which are lentivirus-inspired synthetic particles that display the vesicular stomatitis virus glycoprotein (VSVG) on the particle envelope to enable fusion and cargo delivery into target cells. Specifically, we tested miniEDVs made with the pH-inducible VSVG fusogen and a C-terminally truncated Gag polyprotein (miniGag) that omits nucleocapsid, capsid N-terminus, and Pol (5, 11). We isolated EDVs from the supernatant of HEK293T cultures transfected with plasmids expressing fusogen, miniGag-HiBiT, and miniGag-Cas9 RNP fusion. Here, the miniGag of these particles was C-terminally tagged with HiBiT, while miniGag-Cas9 was complexed to a β2-microglobulin (B2M)-directed sgRNA (Fig. 1*B*; *SI Appendix*, Fig. S1*B–C*). EDVs were incubated with HEK293T cells expressing LgBiT at 4°C, which allows particles to bind to cell surfaces without internalization (12, 13). We then washed the cells to remove unbound EDVs. For a subset of the cells, we quantified the total number of bound particles by adding a detergent to permeabilize all the EDVs and the cells, allowing all present LgBiT and HiBiT to reconstitute and produce luminescence. For a matched subset of cells, we quantified the endosomal escape quantity by moving the cells to 37°C to allow endocytosis. Using this assay, we added an initial dose of ∼11,000 EDVs per cell to HEK293T. Of the 46.3 ± 1.8 EDVs that bound per cell, 42.6 ± 3.3 EDVs escaped the endosome (Fig. 1*C*). This equates to a surprisingly high 91.94% ± 8.05% endosomal escape efficiency (Fig. 1*D*). These results show that EDVs have essentially perfect cytoplasmic delivery once a particle is able to bind the cell surface. Time-course measurements of escape showed rapid EDV cytosolic entry on the minute timescale, with ∼87% escape at 30 minutes and ∼100% escape by 90 minutes (Fig. 1*E*).

### Endosomal escape efficiencies vary among different particle types

We wondered how lentiviral particles pseudotyped with the VSVG fusogen would behave relative to EDVs. We began with a second-generation lentiviral packaging plasmid psPAX2 and tagged Gag at its C-terminus with HiBiT (Fig. 2*A*). The lentiviral vector had the same VSVG fusogen on the surface as the EDVs and packaged a transgene encoding EGFP. Out of ∼11,000 virions dosed per cell in our assay, we observed 108.2 ± 4.0 virions bound to cells, with 34.9 ± 3.4 particles escaping into the cytoplasm (Fig. 2*B*). This yielded an endosomal escape efficiency of 32.2% ± 3.3% (Fig. 2*C*), similar to studies of dengue virus and influenza A virus for which endosomal escape efficiencies of 17% and ∼30%, respectively, have been reported (7, 8).

**Figure 2.**
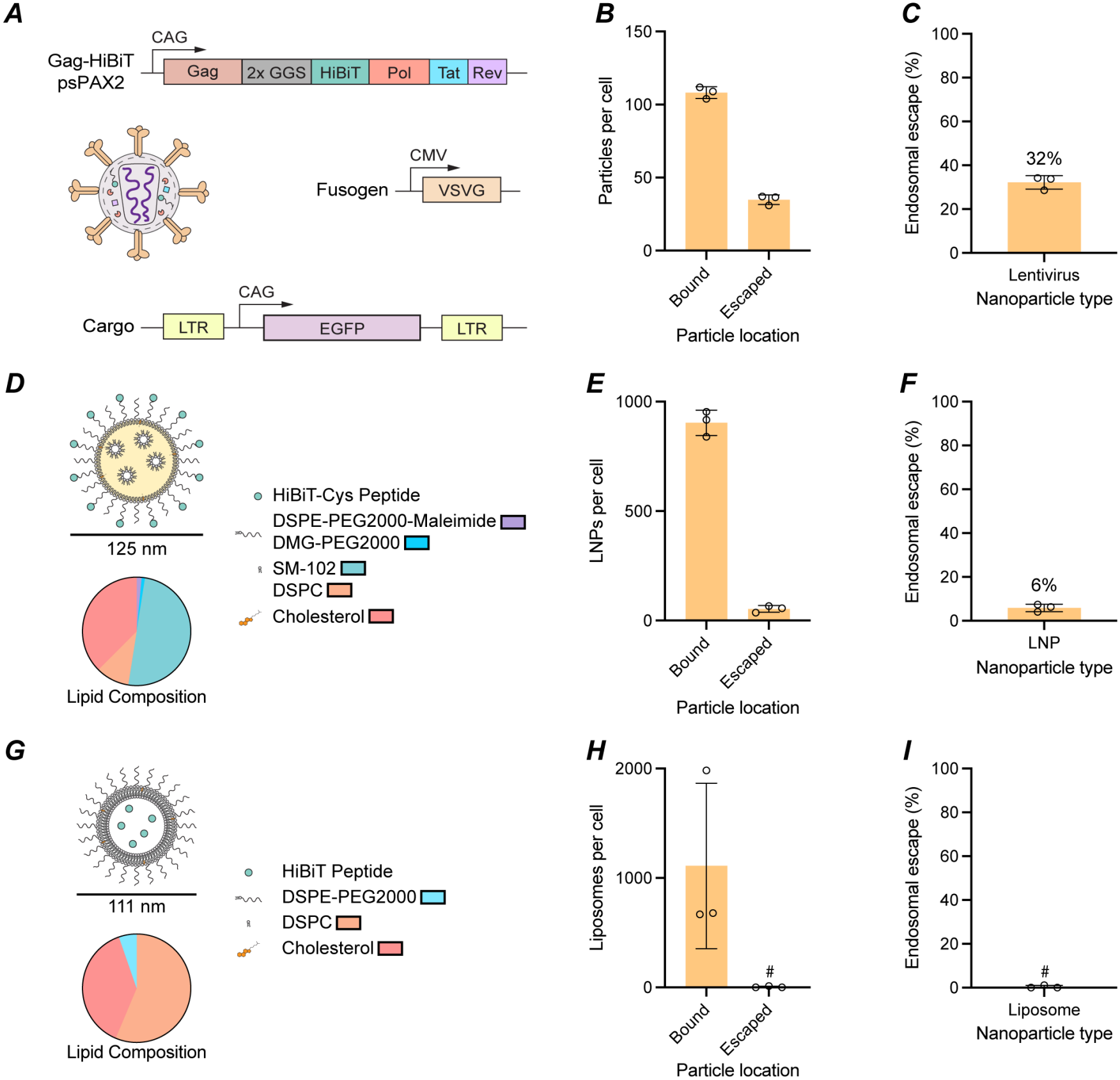
Endosomal escape rates vary widely across nanoparticle systems. **(A)** Diagram of the lentiviral production plasmids and the particle tag plasmid consisting of HiBiT peptide fused to the C-terminus of the Gag protein. **(B)** 108.2 ± 4.0 virions bound per cell, with 34.9 ± 3.4 virions escaping per cell. **(C)** Lentivirus had a 32.2% ± 3.3% endosomal escape efficiency. **(D)** 125 nm LNPs were based on a clinically approved formulation, contained DSPC, DSPE-PEG2000-Maleimide, and cholesterol, and were subsequently conjugated to HiBiT-Cys peptide. **(E)** 903.5 ± 58.0 LNPs bound per cell, with 53.0 ± 15.4 LNPs escaping. **(F)** 5.87% ± 1.75% of bound LNPs escaped the endosome. **(G)** 111 nm liposomes were generated from a clinically validated formulation containing DSPE-PEG2000, DSPC, and cholesterol and loaded with aqueous HiBiT peptide. **(H)** 1110.1 ± 756.1 liposomes bound per cell, with a sub-LOD number of escaped particles (-13.4 ± 31.0). **(I)** Liposomes had a sub-LOD endosomal escape efficiency (-1.21% ± 2.91%). Values are shown as mean ± SD (n = 3). All error bars represent SD. All values were above LOD and LOQ unless otherwise stated or indicated with (#) or (‡), respectively. Negative blank-corrected values less than the LOD were displayed as zero.

We next tested clinically relevant nonviral delivery vectors including LNPs and liposomes (2, 3). We began with an LNP formulation based on the SM-102 ionizable lipid (used in the FDA-approved Spikevax COVID-19 mRNA vaccine) and then conjugated the HiBiT peptide onto the surface of the LNPs using maleimide-cysteine chemistry (Fig. 2*D*) (14). The LNPs were 125 nm in hydrodynamic diameter with a polydispersity index (PDI) of 0.102 (*SI Appendix*, Fig. S2 *A*), similar to the published size of the SM-102 formulation (15). Of the initial ∼11,000 LNPs dosed per cell, we found that 903.5 ± 58.0 LNPs bound per cell (Fig. 2*E*). We observed that 53.0 ± 15.4 LNPs escaped (Fig. 2*E*) for an efficiency of 5.87% ± 1.75% (Fig. 2*F*), in agreement with published values (2, 3, 16).

Liposomes were synthesized according to a published clinical formulation (Doxil; liposomal doxorubicin) (Fig. 2*G*) (17) and were 111 nm in hydrodynamic diameter with a PDI of 0.043 (*SI Appendix*, Fig. S2*B*). To confirm HiBiT encapsulation, we added purified LgBiT and furimazine with or without Triton X-100 and/or proteinase K (*SI Appendix*, Fig. S2*C*). We then repeated our assay by initially dosing ∼111,000 liposomes per cell, finding 1,110.1 ± 756.1 particles bound per cell, with the number of escaped particles below the limit of detection (Fig. 2*H*). This translates into an endosomal escape efficiency below the limit of detection, consistent with previous quantification (Fig. 2*I*) (18). Overall, our data agree with previous measurements of endosomal escape, validating our assay and revealing wide-ranging escape capabilities of viral, virally derived and nonviral delivery vectors.

### VSVG fusogen integrity and density tune endosomal escape potential

The unexpectedly efficient endosomal escape of EDVs relative to LNPs or liposomes suggested that the VSVG fusogen mediates both cell entry and intracellular trafficking. VSVG is a class III fusogen notable for its low-density lipoprotein receptor (LDLR) binding domain and low-pH-inducible fusion domain (19). To test VSVG function, we generated VSVG mutants including VSVG^P127D^ with a mutated fusion domain and VSVG^K47Q, R354A^, which lacks LDLR binding ability (Fig. 3*A*; *SI Appendix*, Fig. S3*A–F*) (19–23). When testing miniEDVs displaying the LDLR-binding, fusion-deficient VSVG^P127D^ mutant, we observed a strong attenuation of endosomal escape efficiency (13.46% ± 2.47%) and ablation of B2M editing efficiency (Fig. 3*B*; *SI Appendix*, Fig. S3*C*). MiniEDVs displaying the binding-incompetent, fusion-proficient VSVG^K47Q, R354A^ mutant escaped the endosome at an efficiency of 7.68% ± 0.59%, suggesting the need for membrane targeting/proximity in fusogen-induced escape (Fig. 3*B*). Finally, miniEDVs generated without the VSVG fusogen, termed bald, displayed an endosomal escape efficiency near or below the limit of detection (3.80% ± 0.70%) (Fig. 3*B*). We note that in the absence of VSVG function, the EDVs exhibited endosomal escape frequencies comparable to those of liposomes and LNPs.

**Figure 3.**
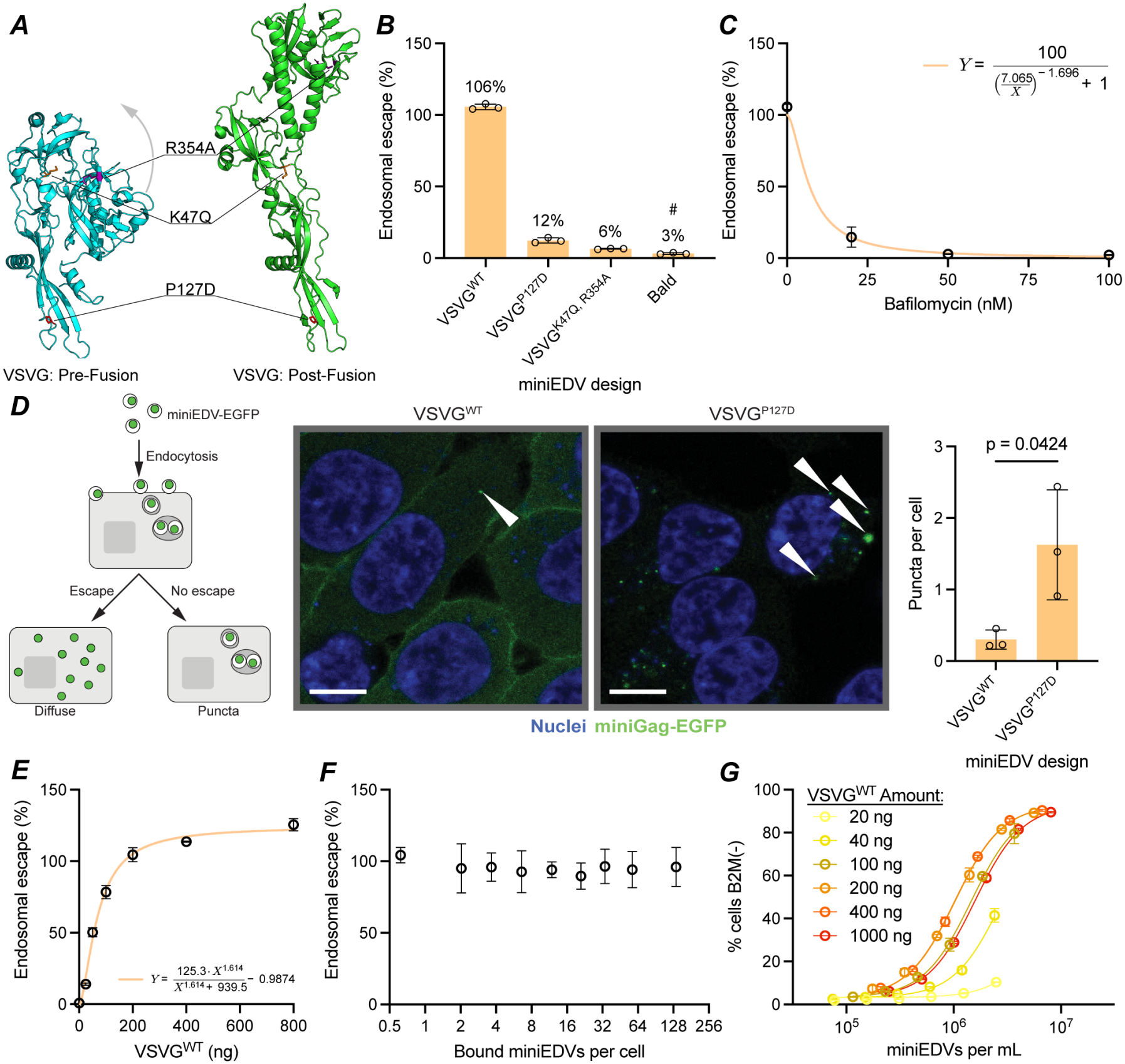
VSVG fusogen density is a key determinant of nanoparticle endosomal escape. **(A)** Schematic of the VSVG structure and mutations (PDB: 9I8Q [left], 9HGN [right]). **(B)** Escape efficiency of miniEDVs pseudotyped with VSVG^WT^, fusion-deficient VSVG^P127D^, LDLR-binding-deficient VSVG^K47Q, R354A^, or no fusogen (bald miniEDVs). **(C)** Escape efficiency of miniEDVs in HEK293T cells decreases with increasing concentrations of bafilomycin, an inhibitor of endosomal acidification. The curve was fitted by nonlinear regression for normalized variable-slope inhibition (R^2^ = 0.9909). **(D)** (Left) Schematic of the EGFP microscopy assay for visualizing the trafficking and subcellular distribution of miniEDVs. (Middle) Confocal microscopy images of HEK293T cells treated with EGFP-miniEDVs pseudotyped with wild-type versus fusion-mutant (P127D) VSVG. Arrowheads point to EGFP puncta in a cell. Scale bar = 10 µm. (Right) Quantification of puncta density in HEK293T cells treated with EGFP-miniEDVs pseudotyped with wild-type versus fusion-mutant (P127D) VSVG. Groups were compared using a two-tailed unpaired t test; n = 3 images per group. **(E)** miniEDV escape efficiency scaled with VSVG fusogen density. The curve was fitted by nonlinear regression using a four-parameter variable-slope dose-response model (R^2^ = 0.9910). All values were above LOD and LOQ except in the 0 ng VSVG^WT^ condition. **(F)** miniEDV escape efficiency was consistently near-perfect across the tested numbers of miniEDVs per cell. **(G)** miniEDV editing of B2M increased with VSVG density up to a 90% editing plateau, as assayed by flow cytometry 4 days after treatment. The curve was fitted globally by an EC50-shift model (global R^2^ = 0.9980). Values are shown as mean ± SD (n = 3). All error bars represent SD. All values were above LOD and LOQ unless otherwise stated or indicated with (#) or (‡), respectively. Negative blank-corrected values less than the LOD were displayed as zero.

We then tested whether endosomal escape depends on endosome acidification, based on VSVG’s activation requiring a low pH environment (24). We treated HEK293T cells with bafilomycin, an inhibitor of vacuolar ATPase, and observed a dose-dependent decrease in escape efficiency down to 2.31% ± 0.36% (Fig. 3*C*), consistent with pH-dependent VSVG-mediated endosomal escape. To visualize the endosomal escape of EDVs directly, we generated fluorescent EDVs using miniGag-EGFP to act as a particle tag for tracking by confocal microscopy and flow virometry (Fig. 3*D; SI Appendix*, Fig. S4). In this assay, we expect efficient endosomal escape to result in broad EGFP cytoplasmic signal distribution, whereas inefficient or absent escape should result in punctate EGFP signal from particle entrapment inside the endolysosomal system (Fig. 3*D*). We produced particles pseudotyped with VSVG^WT^ and fusion-deficient VSVG^P127D^ and added these particles to HEK293T cells. VSVG^WT^ particle-treated cells showed diffuse cytoplasmic signal with few puncta (Fig. 3*D*), consistent with the nearly 100% endosomal escape detected in the split-nanoluciferase assay. VSVG^P127D^ particle-treated cells showed mostly punctate signal, with ∼5.4 times as many puncta as cells treated with wild-type VSVG particles (Fig. 3*D*). We additionally found that particles that cannot escape efficiently are likely destined for lysosome localization as supported by visualization with lysosome-targeting dyes (*SI Appendix*, Fig. S5*A*). These results suggest that trapped therapeutic molecules may be degraded and, as a result, cannot reach their intended target.

We ask whether the endosomal escape efficiency of EDVs could be tuned by varying the surface density of VSVG. To modulate VSVG density on miniEDVs, we titrated the amount of VSVG-encoding plasmid during miniEDV production and saw a corresponding increase in per-particle VSVG band intensity (*SI Appendix*, Fig. S6*A*). We found that increasing VSVG density increased the number of total bound particles at a matched input dose, consistent with increased LDLR binding activity (*SI Appendix*, Fig. S7*A*). Crucially, increasing the amount of VSVG plasmid led to an increase in escape efficiency and editing efficiency (Fig. 3*E; SI Appendix*, Fig. S7*B*). We also found that particles without any VSVG escaped below the 0.98% limit of detection (0.84% ± 0.09%), which may represent a basal level of permeability and is close to the widely cited 1–2% endosomal escape efficiency of lipid nanoparticles and cell-penetrating peptides (CPPs) (Fig. 3*E*) (1, 2). In parallel experiments, titrating VSVG plasmid dosage for lentiviral production resulted in a maximum endosomal escape efficiency of 34.3% ± 2.91% (*SI Appendix*, Fig. S7*C*).

We next asked if the particle dose impacts endosomal escape, as more particles in the endosome could represent more opportunities for disruption and exhibit cooperative effects. Varying the number of bound EDVs (0.62 to 135.03 bound miniEDVs per cell), we noted that the endosomal escape rate was consistently near 100% (Fig. 3*F*). This result suggests a mechanism in which a single particle in the endosome may enter the cytoplasm independently, supporting entry via membrane fusion. This is further supported by the absence of Gal8-GFP puncta formation following EDV treatment, otherwise present in LNP and chloroquine treated cells (*SI Appendix*, Fig. S8*A*) (25). Gal8 (galectin-8) is known to bind disrupted endosomes. We observed a sigmoidal relationship between the EDV dosage and genome editing efficiency that scaled with endosomal escape efficiency, saturating β2-microglobulin editing at ∼90% (Fig. 3*G*) when endosomal escape was nearly 100%. These results suggest that an optimized fusogen density can lead to essentially perfect cytoplasmic delivery once a particle is able to bind the cell surface.

### EDV delivery is efficient in other cell types

We next wondered how many EDVs per cell are required to observe genome editing and whether our results with VSVG are generalizable to other cell types. We first quantified the number of bound EDVs required to induce editing in HEK293T cells, revealing that ∼90 bound miniEDVs per cell are required for half-maximal editing. This corresponds to cytoplasmic delivery of ∼20,000 Cas9 molecules or ∼16,000 Cas9–sgRNA complexes based on molecular cargo loading estimates (Fig. 4A, *SI Appendix*, Fig. S3*D–E*).

**Figure 4.**
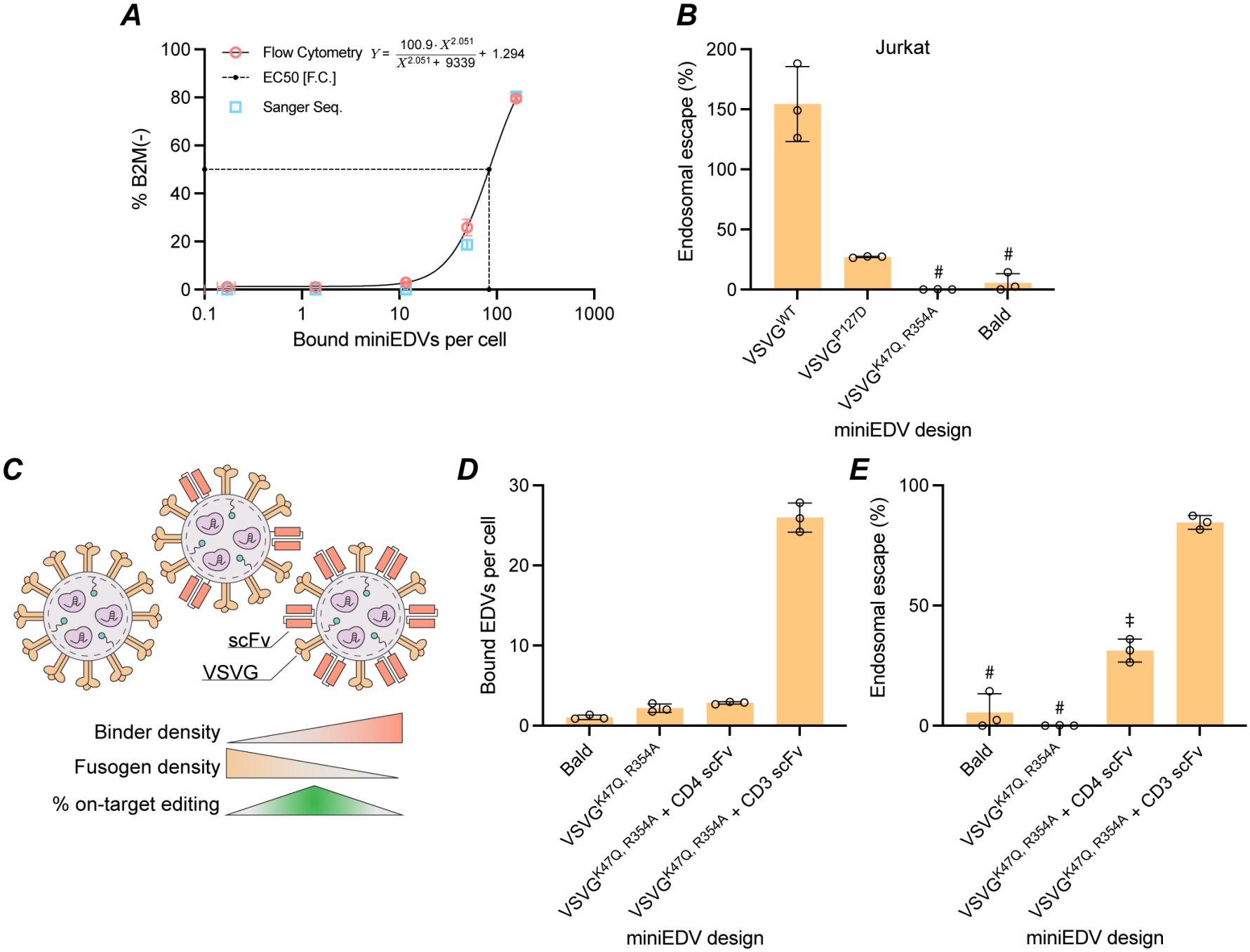
VSVG-pseudotyped miniEDVs effectively escape the endosomes of other cell types and can be retargeted. **(A)** B2M editing in HEK293T as a function of the number of bound miniEDVs per cell. The curve was fitted by nonlinear regression using a four-parameter variable-slope dose-response model fitted to the flow cytometry (F.C.) data (R^2^ = 0.9982). **(B)** VSVG-pseudotyped miniEDVs have near-perfect endosomal escape efficiencies in Jurkat E6.1 cells. **(C)** Antigen-specific binders can be pseudotyped alongside VSVG with minimal impact on miniEDV escape efficiency. **(D)** CD3 scFv successfully retargets VSVG^K47Q, R354A^-pseudotyped miniEDVs for binding to Jurkat E6.1. **(E)** CD3 scFv + VSVG^K47Q, R354A^-pseudotyped miniEDVs maintain high endosomal escape efficiencies in Jurkat E6.1 cells. Values are shown as mean ± SD (n = 3). All error bars represent SD. All values were above LOD and LOQ unless otherwise stated or indicated with (#) or (‡), respectively. Negative blank-corrected values less than the LOD were displayed as zero.

We next used the Jurkat E6.1 T cell line to generate a monoclonal population stably expressing cytoplasmic LgBiT-β-actin. In these cells, VSVG^WT^-displaying particles escaped the endosome at >100% efficiency as tested in an Endurazine time-course assay, likely due to differences in cellular esterase-driven metabolism of Endurazine into furimazine between lysis and non-lysis groups (Fig. 4*B*). By comparison, the corresponding estimates were ∼27% and ∼0.1% for the VSVG^P127D^ (fusion-deficient) and VSVG^K47Q, R354A^ (LDLR-binding-deficient) particles, respectively (Fig. 4*B*). Overall, these results suggest that EDVs’ high endosomal escape efficiency is not cell-type exclusive and the chassis may serve as a highly efficient delivery modality across tissue types.

Finally, we tested whether retargeting of VSVG-displaying EDVs from LDLR binding to recognition of other cell-surface ligands affects endosomal escape efficiency (Fig. 4*C*). We generated EDVs expressing the VSVG^K47Q, R354A^ fusogen (fusion-proficient, LDLR-binding-deficient) and either an anti-CD3 scFv or an anti-CD4 scFv. Particle binding and endosomal escape measured in Jurkat E6.1 cells dosed with ∼15,000 EDVs per cell revealed a cell binding rate of ∼26 and ∼3 bound EDVs per cell, respectively, and escape efficiencies of ∼85% and ∼31%, respectively (Fig. 4*D, E*). These results support the conclusion that VSVG fusogen activity can provide near-perfect endosomal escape capacity irrespective of cell surface receptor binding specificity.

## Discussion

Molecular delivery remains a major challenge to cell and gene therapies due in part to unknown or inefficient pathways of therapeutic molecule trafficking into and within cells. In this study, we compared cell entry and endosomal escape efficiencies of viral, virally derived and nonviral particles capable of carrying genome editing cargo into cells. Using a split-nanoluciferase assay that reports on both cytoplasmic and endosomal intracellular localization, we assessed and compared trafficking behavior of delivery particles, including enveloped delivery vehicles (EDVs), lentivirus, lipid nanoparticles (LNPs), and liposomes. Surprisingly, EDVs were the most effective at both cell entry and endosomal escape, with near 100% of EDVs entering cells showing the ability to exit from endosomes. Further experiments showed that this capability results from the density and functionality of surface-displayed VSVG fusogen proteins on EDVs, leading to more robust nuclear delivery of genome editors relative to any of the other delivery modalities tested here. In particular, we found that only a few percent at most of LNPs and liposomes are capable of endosomal escape, consistent with previous reports using alternative measurement methods. These data imply that higher doses of LNPs or liposomes would be necessary for comparable levels of molecular delivery in cells, a conclusion in line with observed levels of genome editing in cells treated with each of these delivery vehicles (26–29).

Our findings set the stage for future exploration of both enhancers and inhibitors of intracellular trafficking, particularly for synthetic particles in which molecular composition can be controlled. It may be possible to tune cargo delivery efficiency and specificity based on fusogen density and other properties of the particle surface that likely affect both cell binding and entry as well as internal trafficking to the nucleus. More broadly, our results imply that viruses have harnessed evolution to build lipid and protein machinery that can efficiently overcome delivery barriers. Using virally derived strategies may help overcome natural cell delivery barriers to enable effective and selective cell- and gene-based therapeutics.

## Materials and Methods

The Supporting Information (SI) Appendix provides a detailed description of the materials and methods. In summary, nanoparticle systems were produced according to published protocols. MiniGag-HiBiT, MiniGag-Cas9, and VSVG-expressing plasmids were transfected into wild-type HEK293T cells 12 hours prior to medium exchange and subsequent EDV harvesting. EDVs were purified via a 0.45 µm PES filter following a 3,700 × g spin of cellular supernatant. Lentivirus was prepared similarly using psPAX2 carrying a HiBiT-tagged Gag and an EGFP-expressing transfer plasmid. Liposomes were formulated with specified lipid compositions and loaded with aqueous HiBiT, while LNPs were coupled to HiBiT using maleimide conjugation. Particles were subsequently washed using a 100 kDa MWCO filter, measured via dynamic light scattering, and quantified using nano-flow cytometry. At 4°C for 30 minutes, these various particle types were incubated atop HEK293T or Jurkat E6.1 stably expressing cytosolic LgBiT-β-actin. Cells were subsequently washed and then warmed to 37°C to quantify nanoluciferase reconstitution measured via an INFINITE 200 Pro plate reader (Tecan) for unperturbed cells, capturing escaped particle abundance, or in 0.01–0.05% digitonin-permeabilized cells, indicating total particle abundance. We divided blank-corrected intact-cell luminescence by the blank-corrected permeabilized-cell luminescence of the corresponding condition to calculate endosomal escape efficiency.

## Acknowledgments

We thank all members of the Doudna laboratory for their thoughtful input on this manuscript, especially Tanja Hann, Mason Hooks, and Kevin Wasko. We also thank Kevin Pastores and Nicole Colligan from the Gladstone Flow Cytometry Facility for help with flow cytometry. The Gladstone Flow Cytometry core is funded by NIH S10 RR028962 and the James B. Pendleton Charitable Trust. We acknowledge the use of ChatGPT for text editing. Funding was provided by the Gladstone Institutes and the Howard Hughes Medical Institute. J.A.D. also receives support from NIH/NIAID (U54AI170792, U19AI135990, UH3AI150552, and U01AI142817), NIH/NINDS (U19NS132303), NIH/NHLBI (R21HL173710), NSF (2334028), DOE (DE-AC02-05CH11231, 2553571, and B656358), Lawrence Livermore National Laboratory, Emerson Collective, and the Innovative Genomics Institute (IGI). J.M.D. is funded by an NIH T32 (GM141323) training grant. J.L.Y.W. was funded by a Natural Sciences and Engineering Research Council of Canada Postdoctoral Fellowship. W.P. acknowledges support from the Cancer Prevention and Research Institute of Texas (CPRIT) grant #RP210153 and the Lizanell and Colbert Coldwell Foundation. We would also like to acknowledge the generous support of the James B. Pendleton Charitable Trust.

