## Supplemental Information for "Surprising efficiency of fusogen-mediated endosomal escape"

### Supporting Information for
Surprising efficiency of fusogen-mediated endosomal escape


Joshua M. Devier[1], Jamie L.Y. Wu[1], Jenny Moore, Wayne Ngo, Hannia V. Balcorta, Roberto Adrian Contreras-Moheno, Wilson Poon, and Jennifer A. Doudna[*]

[1]J.M.D. and J.L.Y.W. contributed equally to this work.
*Corresponding author: Jennifer A. Doudna

**Email:** doudna@berkeley.edu


**This PDF file includes:**

Supporting text
Figures S1 to S10
Tables S1 to S2
SI References

### Materials and Methods

**Cell Culture.** HEK293T cells were cultured in Dulbecco's Modified Eagle Medium with L-Glutamine, 4.5 g/L Glucose and Sodium Pyruvate (DMEM, Corning, MT10013CM) supplemented with 10% FBS (VWR, 97068-085), 100 U/mL Penicillin (Gibco, 15140122), and 100 µg/mL Streptomycin (Gibco, 15140122). Cells were grown in an incubator at 37°C and 5% CO2 and passaged every 3-4 days at 80% confluency using 0.25% Trypsin-EDTA (Gibco, 25200056). Cultures were grown in 150 mm surface-treated culture dishes (Fisher Scientific, FB012925). Cells were counted using a Countess II Automated Cell Counter and associated slides with a 0.4% Trypan blue solution (Invitrogen, C10312)**.** Jurkat E6.1 cells were cultured in RPMI-1640 (Gibco, 11875093) supplemented with 10% FBS (VWR, 97068-085), 100 U/mL Penicillin (Gibco, 15140122), and 100 µg/mL Streptomycin (Gibco, 15140122). Cultures were grown in 225 $cm^2$ treated flasks (Thermo Scientific, 159933).

**Cloning.** Plasmids were assembled from DNA fragments (Twist Bioscience) using NEBuilder® HiFi DNA Assembly Master Mix (New England Biolabs, E2621X). Plasmids were introduced into Mach1 E. coli cells (Thermo Fisher Scientific, #C862003) using the Mix & Go E. coli Transformation Kit (Zymo Research, #T3001). The cells were grown using Miller’s LB Broth (Corning, 46-050-CM), and the plasmids were purified using the ZymoPURE II Plasmid Maxiprep Kit (Zymo Research, D4203). Assembled plasmids were visualized using gel electrophoresis via SYBR™ Safe DNA Gel Stain (Invitrogen, S33102), 6X purple Gel Loading Dye (no SDS; New England Biolabs, B7025S), and 1 kb Plus DNA Ladder (New England Biolabs, N3200L). All plasmids were verified via sequencing (Plasmidsaurus). Plasmid concentrations were quantified using a NanoDrop™ One Microvolume UV-Vis Spectrophotometer (Thermo Scientific, ND-ONE-W).

**Western Blotting.** EDV particles were harvested and lysed in ice cold RIPA Buffer (Thermo Scientific, #89901) supplemented with 1X HALT Protease and Phosphatase Inhibitor Cocktail (Thermo Scientific, #78440). Protein concentration was determined using Pierce BCA Protein Assay Kit (Thermo Scientific, #A65453) with bovine serum albumin (BSA) as the standard. 20 µg of protein were mixed with 4X Laemmli sample buffer (Bio-Rad, #1610747) containing 2-mercaptoethanol and denatured by boiling at 95°C for 5 minutes. Samples and Bio-Rad Precision Plus Protein Kaleidoscope Standards (Bio-Rad #1610375EDU) were loaded onto a 4-20% Criterion TGX Precast Midi Protein Gel (Bio-Rad, #5671094) and subjected to electrophoresis at 120 V for 2 hours. Proteins were transferred from the gel onto a nitrocellulose membrane using Bio-Rad Trans-Blot Turbo Transfer System (Bio-Rad, #1704150). The membrane was incubated with 5% non-fat milk in tris-buffered saline containing 0.1% Tween-20 (TBST) for 1 hour at room temperature with gentle shaking. After blocking, the gel was split and stained for each respective target. Primary antibodies were incubated for 2 days (VSVG, Kerafast, #8G5F11) or up to 5 days (Cas9-FLAG Tag, Cell Signaling Technology #2368S). After three 10-minute washes with TBST, the membranes were incubated with HRP for 45 minutes. Membranes were washed with TBST three times for 10 minutes each before visualization with SuperSignal West PICO Plus Chemiluminescent substrate (Thermo Scientific, #34580) on a Bio-Rad ChemiDoc Imaging System. Bands were quantified using Bio-Rad Image Lab software. Data were analyzed using Excel and graphed using GraphPad Prism.

**ELISA.** EDV particles were normalized by particle concentration and harvested and lysed in ice cold RIPA Buffer (Thermo Scientific, #89901) supplemented with 1X HALT Protease and Phosphatase Inhibitor Cocktail (Thermo Scientific, #78440). ELISA was performed according to the manufacturer's instructions using Cell Biolabs Cas9 (CRISPR Associated Protein 9) ELISA Kit (Cell Biolabs #PRB-5079). 100 µL of Cas9 Standard or sample was incubated for 1 hour at RT with gentle shaking on the Anti-Cas9 antibody coated plate. Wells were washed three times with 250 µL 1X Wash Buffer. 100 µL of diluted Biotinylated Anti-Cas9 antibody was added to each well and incubated for 1 hour at RT with gentle shaking. Wells were washed three times with 250 µL 1X Wash Buffer. 100 µL of diluted streptavidin-Enzyme conjugate was added to each well and incubated for 1 hour at RT with gentle shaking. Substrate solution was warmed to RT before use. 100 µL of substrate solution was added to each well including blanks and incubated at RT for 15 minutes with gentle shaking. 100 µL of stop solution was added to each well and signal was read immediately at 450 nm on the Infinite 200 PRO (Tecan).

**RT-qPCR:**
EDV particles were normalized by particle concentration and harvested and lysed in Zymo DNA/RNA Shield DirectDetect buffer (Zymo Research, #R1400) and snap frozen on dry ice. Samples were thawed on ice prior to RT-qPCR. RT-qPCR was performed using Luna Probe One-Step RT-qPCR 4X Mix with UDG (NEB #M3019) following the manufacturer's instructions with a custom TaqMan small RNA assay (Applied Biosystems, 4398987) tailored for each gRNA sequence and the unmodified gRNA as a quantification standard. RT-qPCR was run on an Applied Biosystems QuantStudio 5 instrument following the manufacturer’s recommended PCR conditions. Data was analyzed using Excel and graphed using GraphPad Prism.

**Transfection, EDV Generation, and Lentiviral Production.** The day prior to transfections, 0.8M HEK293T cells were cultured in 2 ml of full DMEM in a treated 6-well plate. Plasmids and polyethylenimine (PEI; Polysciences, #23966) were separately diluted in OptiMEM (Gibco, 31985070) and combined to complex for 30 minutes. MiniEDVs were generated with fusogens particular to set experiments, including $VSVG^{WT}$, $VSVG^{P127D}$ (fusion-defective), or $VSVG^{K47Q, R354A}$ (LDLR-binding-defective). MiniEDVs were also generated by tagging miniGag with HiBiT or EGFP. PEI was added at a 3:1 ratio to plasmid DNA. Following complexation, the solution was added dropwise across each well and gently rocked to mix. 12 hours following PEI addition, medium was exchanged with 2 ml of OptiMEM. OptiMEM supernatant was harvested 24 hrs. following media swap. Harvested EDV/viral supernatant was spun for 10 min at max RCF (3700 × g) and subsequently sterile filtered through a 25 mm 0.45 µm PES membrane (VWR, 76479-020). Filtrate was kept on ice between experiments (1). When indicated, particles were concentrated by ultracentrifugation in an Optima XE-90 (Beckman Coulter, A94471) with an SW 32 Ti rotor (Beckman Coulter, 369650) at 100,000 × g for 75 min within a 25 x 89 mm Ultra-Clear tube (Beckman Coulter, 344058). 2 mL of 7% OptiPrep (Sigma-Aldrich, D1556-250mL) in 1X PBS (Corning, 21-040-CM) was added to all tubes using a sterile needle and tubes were made mass equivalent using PBS. Spin supernatant was discarded by inversion and EDVs were reconstituted using the desired volume of OptiMEM. Flow virometry of EDVs, Lentivirus, and other samples diluted with EV Diluent (NanoFCM) was conducted using the Flow Nanoanalyzer (NanoFCM) using 2,000 – 10,000 events blanked on OptiMEM.

Lentiviral production mirrored EDV generation instead using a 2nd generation packaging plasmid psPAX2 and a transfer plasmid of interest, in addition to pMD2.G. When producing lentivirus for cell line generation, 2 mL DMEM was used in pre-harvest media exchange. When producing lentivirus for escape quantification, 2 mL OptiMEM was used for media exchange. Quantification was conducted on the Flow Nanoanalyzer as previously described.

**Liposome Synthesis.** Liposomes were synthesized by mixing DSPC / cholesterol / PEG-DSPE(2000) = 56.3 / 38.3 / 5.3 mol% in chloroform and evaporating until dry. 300 µL of 0.36 mg/mL HiBiT peptide solution (Biomatik) was added into the dried lipid mixture and vortexed at 70°C until dissolved (2). This solution was moved into a gas-tight syringe within a Mini Extruder Pro (Avanti Research, A81411) warmed to 65°C and passed through a 100 nm polycarbonate membrane 21X (Avanti Research, A89010). The resultant solution was washed 5X with 10 mL of PBS in a 15 mL 100 kDa MWCO Amicon Ultra Centrifugal filter (Millipore, UFC910008) spun at 4,000 × g for 40 minutes. Wash flow through was saved for downstream quantification and washed particles were measured via dynamic light scattering on a BeNano 180 Zeta Max (Bettersize) and stored at 4°C.

**LNP Synthesis**. LNPs were synthesized using the LNP-102 Exploration kit (Cayman Chemical, 35425) and DSPE-PEG(2000)-maleimide (Biopharma PEG, LP096022) at the following ratios: SM-102 / DSPC / cholesterol / DMG-PEG(2000) / DSPE-PEG(2000)-maleimide = 50 / 10 / 37.5 /

1 / 1.5 mol% (3). For peptide conjugation, we used an N-terminal cysteine-containing HiBiT peptide with a molecular weight of 1,423.73 g/mol. We used a 1:5 maleimide-to-thiol molar ratio, corresponding to a five-fold molar excess of the HiBiT peptide. The peptide was prepared at 1 mg/mL in PBS, added to the maleimide-functionalized LNPs, and left to react for two hours on a rotator. After conjugation, the LNPs were washed with PBS using 30 kDa MWCO Amicon Ultra Centrifugal filters (Millipore, UFC803024) for 15 minutes at 7,500 × g. The resultant LNPs were quantified using dynamic light scattering and stored at 4°C.

**Endosomal Escape Quantification.** The day prior to quantification, a white-walled, flat, Nunclon Delta-treated 96-well plate (Thermo Scientific, 136101) was coated with 100 µL 0.01% sterile Poly-L-Lysine Hydrobromide (Sigma-Aldrich, P4707-50ML) for 10 minutes, triple washed with 200 µL Cell-culture grade Water (Corning, 25-055-CV), and allowed to dry inverted in a biosafety cabinet for > 2 hrs. HEK293T-LgBiT cells were plated at 72,000 cells/well in a coated plate in full DMEM and cultured overnight. For a time-course assay (Fig. 1E, 3B, 3C, 3F, 4B, 4D, 4E), medium was replaced with 1X Nano-Glo® Endurazine Live Cell Substrates (Promega, N2571) in OptiMEM two hours prior to transduction. EDVs were harvested, concentrated, and quantified as indicated above. Except when assaying concentration titrations, all particles were diluted to the sample concentration for experimentation. Two hours post-Endurazine addition, particles and cells were chilled on ice for 5 min. Endurazine supernatant was removed and stored, while 80 µL of particle solution was carefully added to cells. The plate was kept at 4°C for 30 mins to enable particle-receptor complexing without internalization. Cells were subsequently triple washed with 100 µL cold PBS. Chilled Endurazine supernatant was added back to cells, in addition to EDVs to titer wells. Digitonin (Invitrogen, BN2006) was added to a final concentration of 0.05% in both binding and titer groups and mixed thoroughly. The plate was then placed into an incubator at 37°C and 5% CO2 to initiate particle internalization and endosomal escape. For a single time point readout (Fig. 1C, 1D, 2B, 2C, 2E, 2F, 2H, 2I, 3E), Endurazine was not added. Instead, volumes were equalized to 80 µL OptiMEM after PBS washing and 20 µL of furimazine solution (Nano-Glo® Live Cell Assay System, Promega, N2012) was added 1 hr post lysis or 4 hrs post-escape. Luminescence measurements were made on the Infinite 200 PRO (Tecan) heated to 37°C and taken until the signal plateaued with a 1 s integration time. Endosomal escape efficacy was calculated as blanked escape group luminescence divided by blanked permeabilized group luminescence (4). NanoFCM-quantified particle counts were used for titer calculations of the number of particles bound and escaped. Limit of detection (LOD) was calculated as 3X SD of the blanking control. Limit of quantification (LOQ) was calculated as 10X SD of the blanking control. All values were greater than LOD and LOQ unless otherwise stated.

**Bafilomycin Endosomal Escape Inhibition Assay.** This assay utilized the Endosomal Escape Quantification method above with bafilomycin A1 (Sigma-Aldrich, B1793-2UG) dissolved in DMSO added into chilled Endurazine and added to cells after the triple PBS wash. DMSO was spiked into bafilomycin-free controls to the equivalent 0.5% v/v. The assay was continued as above.

**Editing Efficiency Quantification.** Particle editing efficiency was assayed using an sgRNA for B2M KO, with cells transduced as in the escape group in the Endosomal Escape Quantification protocol, except without the addition of Endurazine or furimazine. The plate was incubated for 4 days at 37°C, 5% CO2. Cells were detached using 100 µL 0.25% Trypsin-EDTA, neutralized with 100 µL full DMEM and split into a 96-well U-bottom plate (Thermo Scientific, 163320) and a 2 mL V-bottom deep-well plate (Corning, 3960) for gDNA extraction and flow cytometry respectively.

Cells to be analyzed for flow cytometry were spun at 300 × g for 5 min, stained with 1 µg/mL APC anti-human β2-microglobulin mouse IgG (BioLegend, 316312) in FACS buffer (1X PBS, 0.5% BSA, 2 mM EDTA) for 30 min at 4°C, and washed twice and resuspended in 200 µL FACS buffer. Samples were analyzed in an Attune NxT Flow Cytometer with CytKick Max Autosampler (Invitrogen) with the following detector settings: 70 mV FSC, 320 mV SSC, 420 mV RL1. Representative gating strategies are shared below (SI Appendix, Fig. S9 *A*).

DNA was extracted from cells using the Monarch Spin gDNA Extraction kit (New England Biolabs, T3010S), amplified by PCR using B2M-directed primers and Q5 Hot Start High-Fidelity 2X Master Mix (New England Biolabs, M0494L), and sent for amplicon sequencing (Elim Biopharm).

**Confocal Microscopy.** For live-cell imaging of EDV trafficking, cells were cultured on a Poly-L-Lysine-coated 8-well Nunc™ Lab-Tek™ II chambered coverglass (Thermo Scientific, 155409PK) at 58,000 cells/well in 200 µL full DMEM the day prior to imaging. The medium was removed and replaced with 80 µL of EDV OptiMEM solution, and the cells were incubated at 37°C, 5% $CO2$ for 4 hrs. The medium was then replaced with staining solution containing 100 ng/mL Hoechst 33342 (Invitrogen, H1399), optionally with LysoPrime Deep Red (Dojindo, L264-10). The cells were subsequently washed 2X and resuspended in 200 µL OptiMEM. Samples were imaged on a Zeiss LSM880 with a 63X/1.4 NA oil-immersion objective and incubated at 37°C, 5% $CO2$. Images were analyzed using FIJI. Puncta were quantified using 16-bit images with the Analyze Particles function within FIJI and divided by cell count for each field of view. Each plotted point represents one field of view.

For LgBiT expression imaging, plates were fixed using 4% paraformaldehyde (Electron Microscopy Sciences #15710-S) at room temperature for 20 minutes. The cells were permeabilized with 0.2% Triton X-100 (Thermo Scientific, #A16046.AE) for 15 min and blocked for 1 hour with 1% bovine serum albumin (BSA) (Sigma-Aldrich, #A9647). After aspiration, 1 or 3 µg/mL anti-LgBiT monoclonal antibodies (Promega, N7100) were added in 1% BSA in DPBS (Corning, 21-031-CV) and incubated at 4°C overnight. After DPBS washes, the cells were incubated with secondary antibodies (anti-Mouse IgG (H+L) Cross-Adsorbed Secondary Antibody, Alexa Fluor™ 647, Thermo Fisher Scientific, A-21239) at 1:10,000 (RT; 1 hour maximum). Cells were washed again before adding DAPI (1 µg/ml in PBS, Invitrogen, D3571) for 5 min at room temperature, then washed again three times. Cells were kept in 100 µl of DPBS with 0.02% sodium azide (Sigma-Aldrich, #S2002) until imaging. Samples were imaged on a Zeiss LSM880 using a 20X/0.8 NA air objective. Images were analyzed using FIJI.

For Galectin-8 imaging, polyclonal HEK293T cells stably expressing EGFP-galectin-8 were seeded into eight-well chambered coverglass slides at 58,000 cells per well in 250 µL of complete DMEM. The following day, medium was replaced with either OptiMEM, 60 µM chloroquine in OptiMEM, miniEDV in OptiMEM, or lipid nanoparticles in OptiMEM. After overnight treatment, cells were stained with 100 ng/mL of Hoechst 33342 at 37°C for 30 min and subsequently washed 2X before live cell imaging on a Zeiss LSM880 using a 20X/0.8 NA air objective (5).

**Data Analysis.** Luminescence was measured in $n \geq 3$ replicates unless otherwise noted and blank-corrected using values from OptiMEM-treated cells. Flow cytometry analysis was conducted in FlowJo v10.10.1 (Waters Biosciences) with included gating strategies (*SI Appendix*, Fig. S9). Statistical analysis and graphing were conducted in Prism 11 (GraphPad). Unprocessed western blots are attached (*SI Appendix*, Fig. S10).

### Figures

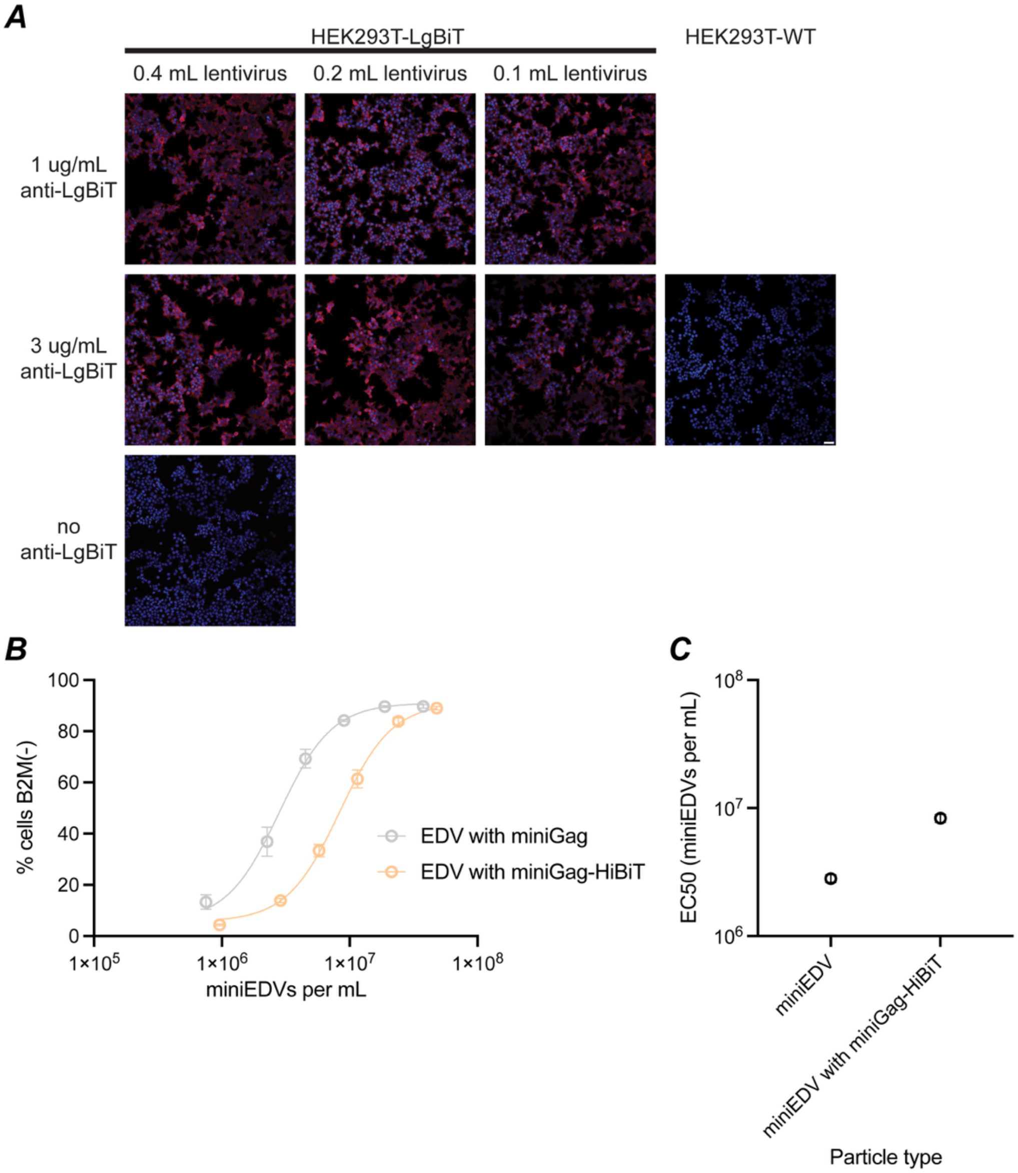


**Fig. S1.** HEK293T-LgBiT and miniEDV-HiBiT characterization. **(A)** Immunofluorescence confocal micrographs of HEK293T transduced with LgBiT-beta-actin-carrying lentivirus at the indicated doses. Scale bar = 50 µm. **(B)** Dose-editing curve of miniEDVs with and without the miniGag-HiBiT tag as measured by flow cytometry. Error bars represent SD. **(C)** EC50 (miniEDVs per mL) of miniEDVs with and without the miniGag-HiBiT tag as measured by flow cytometry. Error bars represent 95% CI.

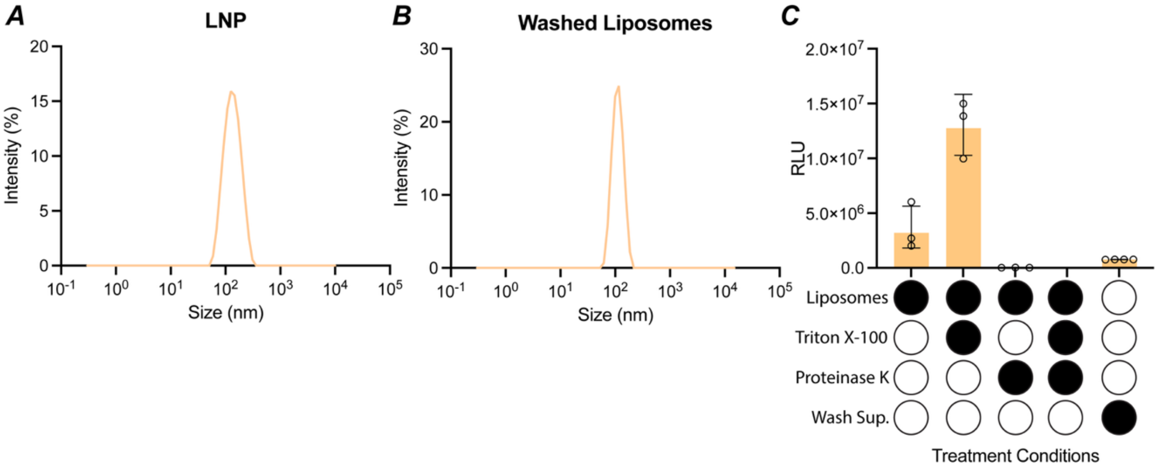


**Fig. S2.** Characterization of HiBiT-carrying liposomes and LNPs. **(A)** DLS size quantification of HiBiT-functionalized LNPs. **(B)** DLS size quantification of HiBiT-loaded liposomes. **(C)** HiBiT-loaded liposome luminescence quantified using purified LgBiT across Triton X-100 and proteinase K treatment conditions. Error bars represent SD.

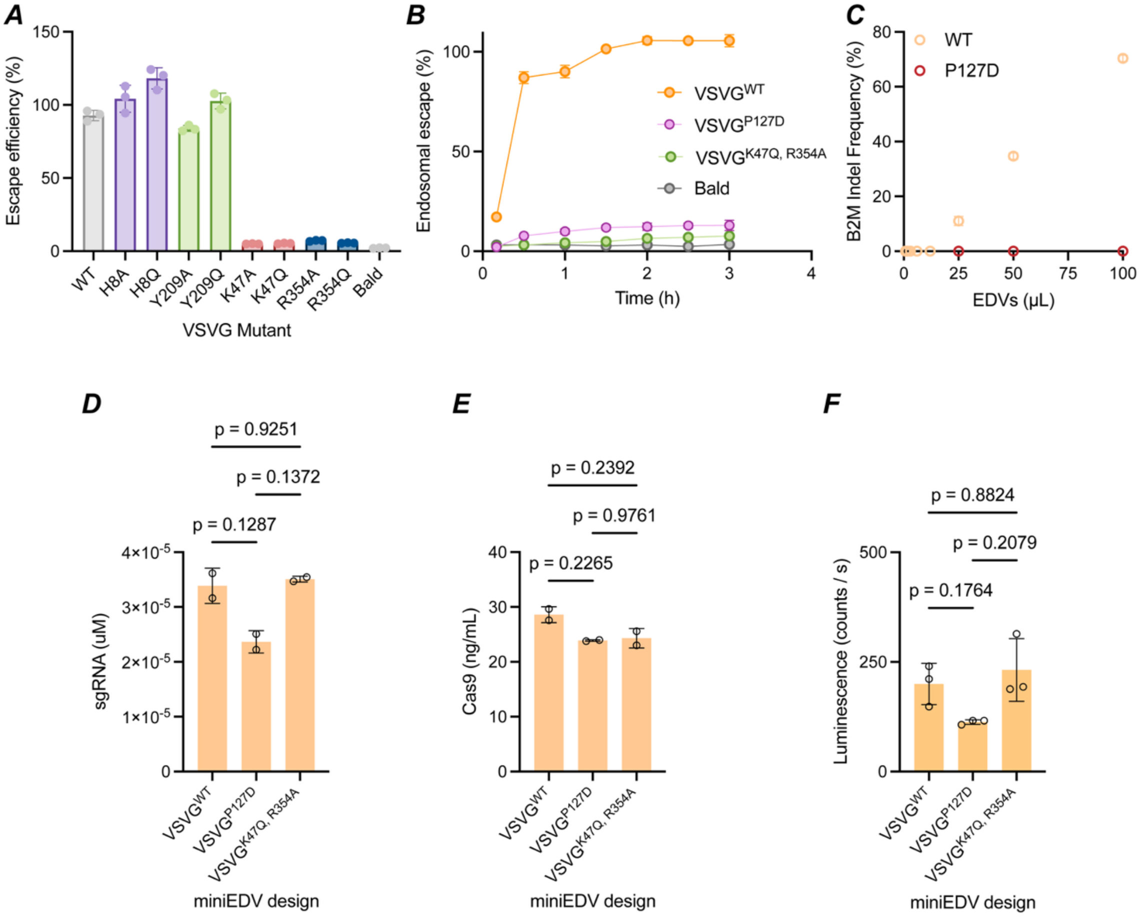


**Fig. S3.** Assessment of VSVG mutants. **(A)** Endosomal escape efficiencies of miniEDVs displaying various VSVG mutants. **(B)** Time course of endosomal escape across VSVG mutants. **(C)** B2M indel frequency of miniEDVs displaying $VSVG^{WT}$ or $VSVG^{P127D}$ as measured by Sanger sequencing. **(D-F)** Comparison of sgRNA concentration by RT-qPCR, Cas9 concentration by ELISA, and particle luminescence across particle- (D-E) and volume-normalized (F) miniEDVs displaying VSVG variants. Groups were compared using Welch’s one-way ANOVA with Dunnett’s T3 for multiple comparison testing. All error bars represent SD.

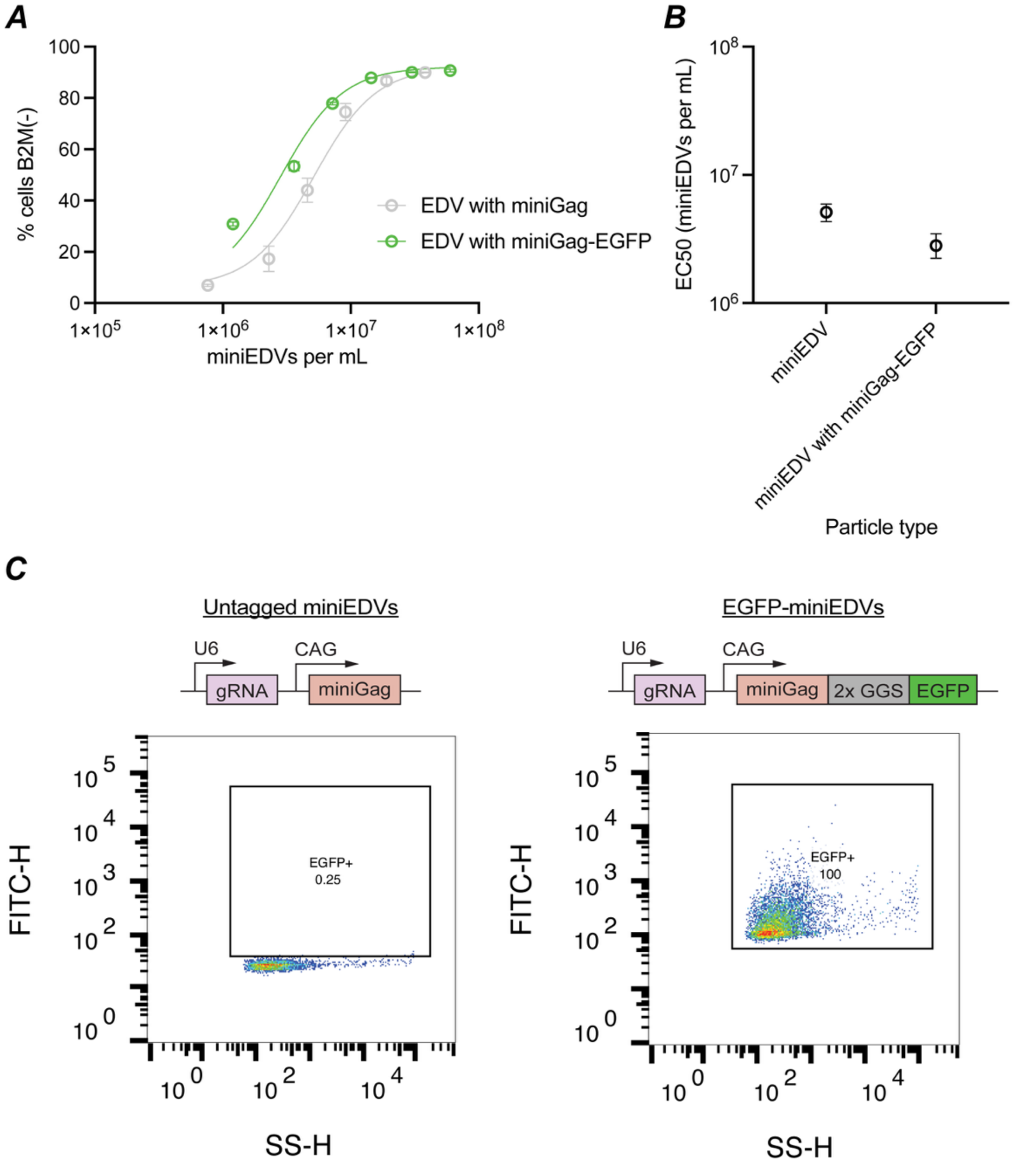



**Fig. S4.** Characterization of EGFP tagging on miniEDV editing. **(A)** Dose-editing curve of miniEDVs with and without the miniGag-EGFP tag as measured by flow cytometry. Error bars represent SD. **(B)** EC50 (miniEDVs per mL) of miniEDVs with and without the miniGag-EGFP tag as measured by flow cytometry. Error bars represent 95% CI. (**C**) EGFP fluorescence was detected in all 6,576 gated flow virometry events for EGFP tagged miniEDVs (6 mW 488 nm excitation, 525/40 nm emission filter).

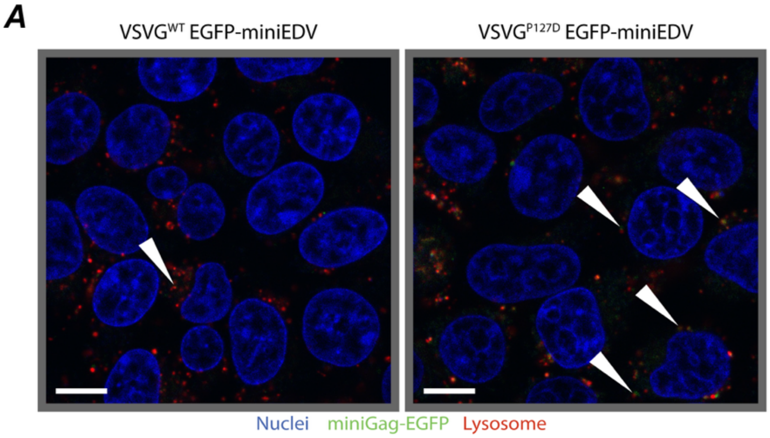


**Fig. S5.** Lysosomal staining of HEK293T cells treated with EGFP-miniEDVs. **(A)** Live HEK293T cells stained with Hoechst 33342 and LysoPrime Deep Red were imaged by confocal microscopy after 4 hrs of incubation at 37°C with EGFP-tagged miniEDVs displaying $VSVG^{WT}$ (left) or $VSVG^{P127D}$ (right) and after a subsequent PBS wash. Arrowheads mark spatial overlap between EGFP puncta and lysosomal dye. Scale bar = 10 µm. Image processing: Noise: Despeckle.

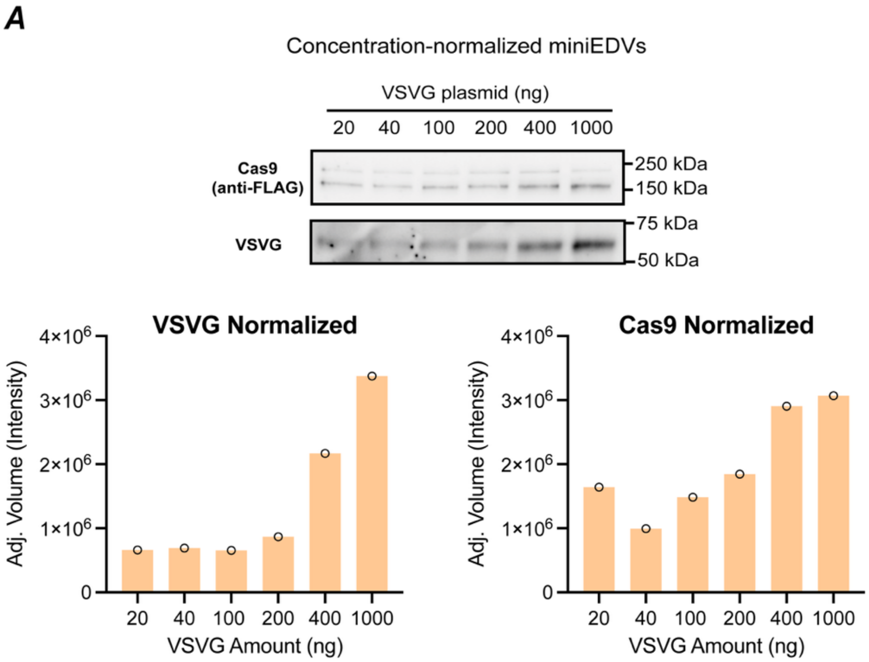


**Fig. S6.** VSVG plasmid dosage increases miniEDV fusogen density. **(A)** Western blotting and quantification of concentration-normalized miniEDVs with anti-FLAG (Cas9) and anti-VSVG.

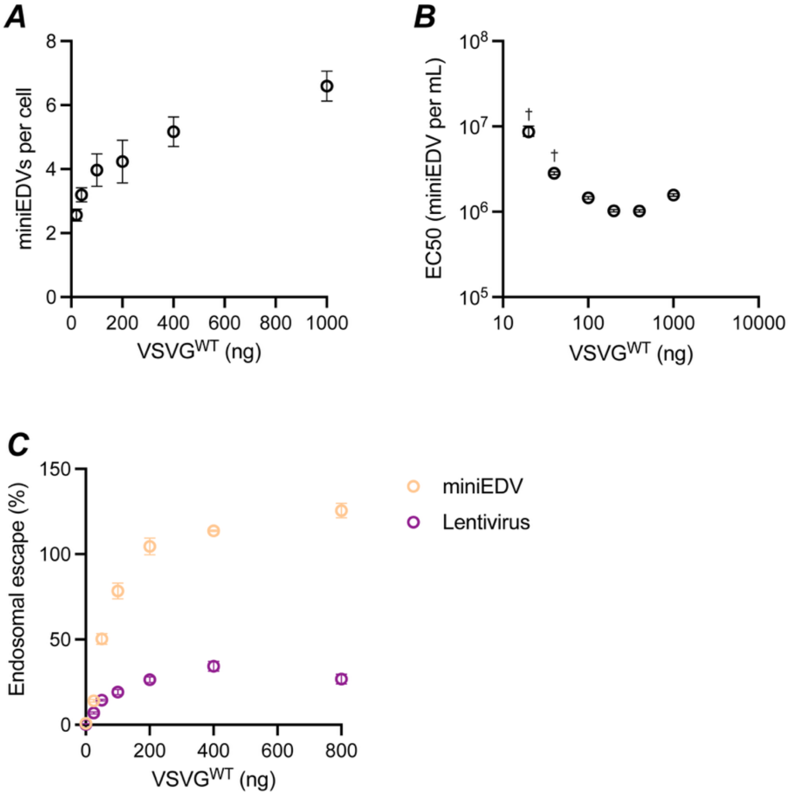


**Fig. S7.** VSVG titration impacts miniEDV binding and editing. **(A)** Bound miniEDVs per cell as a function of VSVG plasmid dosage. Error bars represent SD. **(B)** EC50 of miniEDVs produced with varying VSVG plasmid dosages as measured by flow cytometry. Error bars represent 95% CI. (†) in the 20 ng and 40 ng conditions indicates an EC50 extrapolated from data below the half-maximal editing dosage. **(C)** Endosomal escape efficiency of miniEDVs and lentivirus across VSVG plasmid dosages. All values were above LOD and LOQ except in the 0 ng $VSVG^{WT}$ conditions (EDV LOD: 0.98%, EDV LOQ: 3.27%, Lentivirus LOD: 0.27%, Lentivirus LOQ: 0.90%). Error bars represent SD.

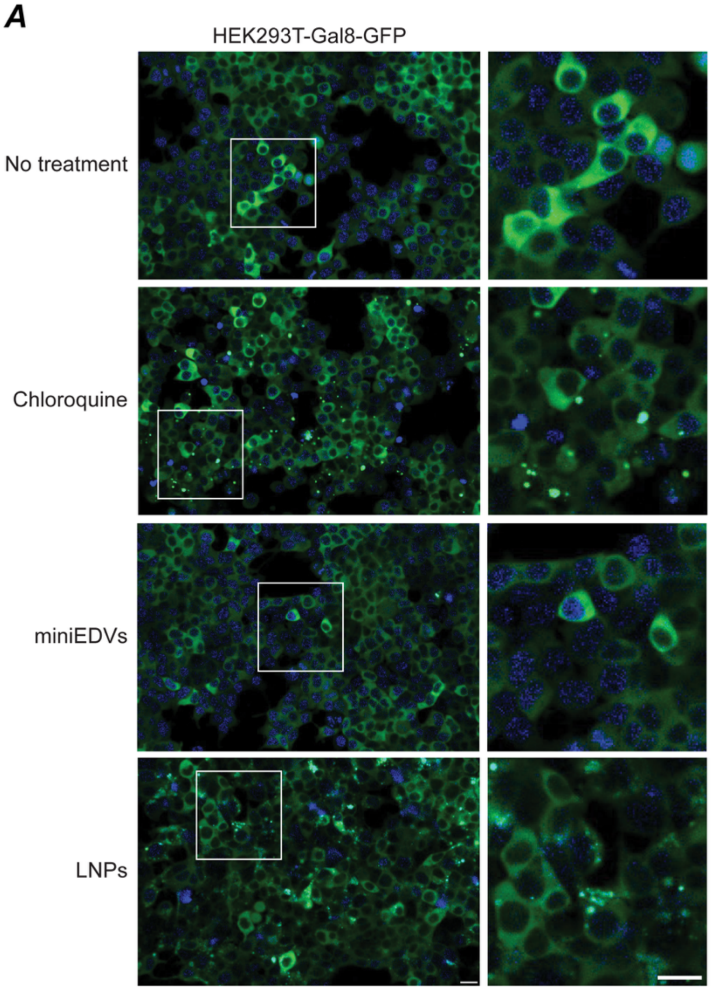


**Fig. S8.** Endosomal damage reporter assay. **(A)** Confocal micrographs of Gal8-GFP-expressing HEK293T treated with OptiMEM, chloroquine, miniEDVs, or LNPs. Scale bar = 20 μm.

***A***

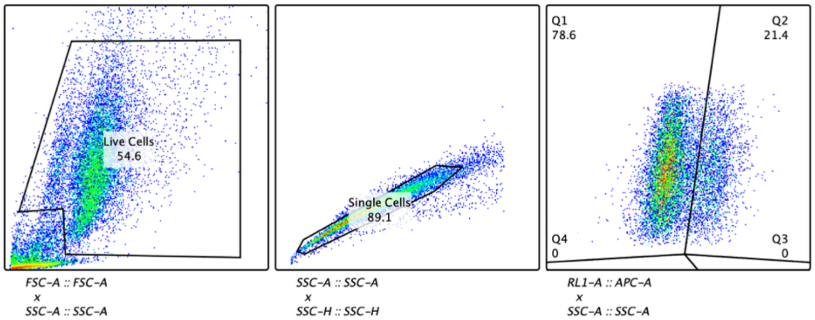



**Fig. S9.** Flow cytometry gating strategy. **(A)** Gating strategy for quantifying B2M expression following miniEDV-mediated KO in a representative HEK293T sample.

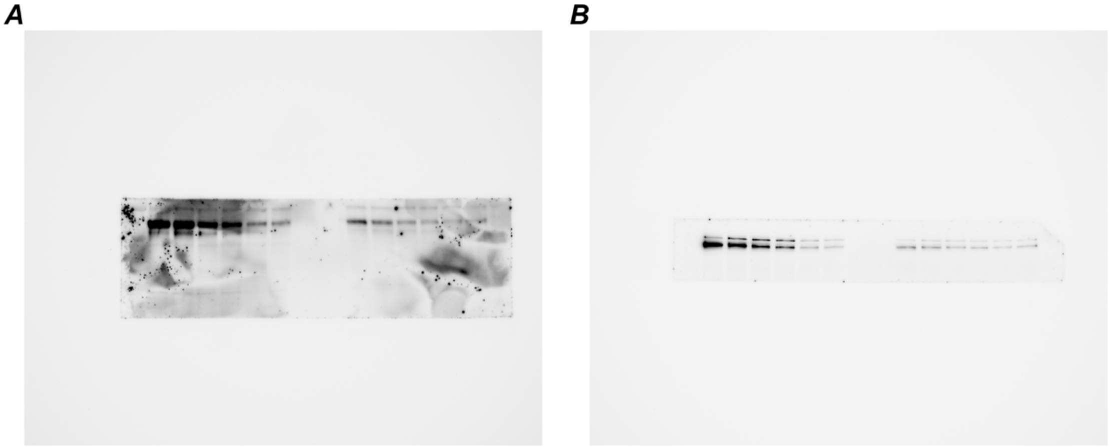


**Fig. S10.** Unprocessed western blots. **(A)** Blot from Figure S6. The membrane was probed for VSVG. **(B)** Blot from Figure S6. The membrane was probed for FLAG-tagged Cas9.

### Tables

**Table S1.** Oligonucleotides used

| Name | Entity | Target | Sequence (5’ to 3’) |
| --- | --- | --- | --- |
| B2M_guide | Protospacer | B2M | GAGTAGCGCGAGCACAGCTA |
| B2M_Sanger_F | Primer | n/a | TCACCCAGTCTAGTGCATGC |
| B2M_Sanger_R | Primer | n/a | GACGCTTATCGACGCCCTAA |

**Table S2.** Antibodies used

| Name | Product Information | Supplier (Catalog #) | Species | Type | Dilution |
| --- | --- | --- | --- | --- | --- |
| anti-B2M | APC anti-human beta2-microglobulin (Clone 2M2; Mouse IgG) | BioLegend (Catalog #: 316312) | mouse | Primary | 1:100 |
| anti-FLAG (Cas9) | DYKDDDDK (FLAG) tag antibody, rabbit polyclonal | Cell Signaling Technology (Catalog #: 2368S) | rabbit | Primary | 1:1000 |
| anti-VSVG | Anti-VSVG | Absolute antibody (Catalog #:8G5F11) | mouse | Primary | 1:1000 |
| anti-LgBiT | Anti-LgBiT Monoclonal Antibody | Promega (Catalog #: N7100) | mouse | Primary | 1:500 or 3:500 |
| anti-Mouse AF647 | Rabbit anti-Mouse IgG (H+L) Cross-Adsorbed Secondary Antibody, Alexa Fluor™ 647 | Thermo Fisher Scientific (Catalog #: A-21239) | rabbit | Secondary | 1:400 |
| anti-rabbit IgG–HRP | Goat anti-rabbit IgG (H+L), HRP conjugate | Thermo Fisher Scientific (Catalog #: 65-6120) | goat | Secondary | 1:1000 |
| anti-mouse IgG–HRP | Goat anti-mouse IgG (H+L), HRP conjugate | Thermo Fisher Scientific (Catalog #: 62-6520) | goat | Secondary | 1:1000 |
